# Quantification of lower-limb inter-joint coordination and variability in active older fallers and non-fallers across walking speeds: a modified vector coding and statistical parametric mapping analysis

**DOI:** 10.64898/2026.12.16.774622

**Authors:** Guilherme Augusto Gomes de Villa, Adriano De Oliveira Andrade, Marcus Fraga Vieira

## Abstract

Gait is a complex skill, especially for older people, as it involves precise coordination between limbs and joints. Therefore, the aim of the present study was to assess whether the joint-coupling coordination and its variability during gait in faller and non-faller physically active older adults is related to the incidence of falls. Sixty physically active participants, 30 young adults (Y), 17 elderly non-fallers (ENF), and 13 elderly fallers (EF), completed randomized 1-minute treadmill walking trials at 80%, 100%, and 120% of their preferred walking speed (PWS). Sagittal-plane kinematics from 16 lower-limb markers were processed across 20 strides to extract hip-knee, knee-ankle, and hip-ankle coupling angles (γ) and coupling angle variability (CAV) using modified vector coding across four gait phases (first double support, single support, second double support, and swing), followed by one-dimensional Statistical Parametric Mapping (SPM1D). Contrary to our initial hypothesis, physically active older adults exhibited higher overall CAV than young adults (p≤0.005), while increasing speed systematically reduced CAV across all groups (p≤0.021). ENF showed the highest discrete CAV at 80% and 100% PWS, whereas EF displayed the highest values at 120% PWS. Crucially, SPM1D pinpointed localized spikes where EF exceeded ENF during mid-FDS at 100% and 120% PWS in knee-ankle (p≤0.010) and at 120% PWS in hip-ankle (p=0.011), alongside altered hip-dominant anti-phase and knee-dominant in-phase patterns (p<0.05). These findings indicate that active older fallers exhibit speed-dependent neuromuscular instability during weight-acceptance transitions, offering objective biomechanical targets for fall-risk screening.

## 1. Introduction

Gait is a complex motor task that requires relatively little cognitive control and is generally considered automatic in healthy adults; however, this automaticity may decline with aging.[1] The aging process is accompanied by changes in spatiotemporal gait parameters, such as reductions in walking speed and step length and increases in inter-step variability, double-support duration, and step width.[2][3] Differences in gait mechanisms between young and older adults occur alongside changes in musculoskeletal, sensory, and muscular functions.[4][5][6]

Alterations in inter-joint coordination reflect reorganized motor strategies required to meet evolving task demands, whereas changes in coordinative variability index the adaptability of the neuromuscular system when responding to biomechanical perturbations [7]. Reduced coordination variability can put older adults at greater risk for falls[8], as a lesser variety of movement patterns can limit responses to disturbances such as obstacles or tripping. However,thehigh peak variability may indicate an increased predisposition to falls or a low level of physical activity.[7], [9]

Among the variables that change during gait, walking speed stands out as an inherent characteristic of the task.[7] Speed increases are usually accompanied by an increase in joint amplitude and torque [10]. Studies linking gait and running speed to coordinative variability have often reported conflicting results because they have examined different joint couplings and speed ranges. For example, Seay et al. reported that running speed influenced coordination, whereas Mehdizadeh et al. suggested that coordination magnitude depended more on the joint pair under study than on walking velocity.[11][12]

Several methods have been proposed to quantify gait variability; among them, vector coding (VC) has gained considerable attention.[13], [14], [12][15], [16], [17], [18], [19] VC estimates coordination based on angle-angle plots of positional kinematic data [20]. Coordination is expressed as an angular value between 0° and 360°, known as the coupling angle (γ); its standard deviation represents coupling angle variability (CAV) between the joints or segments. In 2008, Chang et al. described gait coordination using four patterns, providing an additional perspective on the dominance of one segment over the other and facilitating clinical interpretation. Since then, this approach has been widely used in coordination-variability studies.[21][11][15], [16], [22], [23], [24], [25] In 2020, Needham et al. expanded these approaches and proposed a standardized color classification, which was adopted in the present study.[19]

Two additional methodological considerations addressed in this study are the number of strides required for reliable quantification of coordination and the segmentation of gait for comparing results. First, there is still no universal consensus regarding the minimum number of strides required for reliable coordinative variability estimation, with recommendations ranging from five [16],ten [7], [26] to fifteen strides [27]. Nevertheless, analyzing fewer than five strides is widely considered insufficient to capture true inter-stride neuromuscular variability [28], [29]. To obtain representative results and improve the temporal specificity of between-group comparisons, 20 strides were analyzed for each participant. Gait was divided into four phases: first double support (FDS; 0-10% of the gait cycle), single support (SS; 11-50%), second double support (SDS; 51-60%), and swing (SW; 61-100%). In the present study, each gait cycle was segmented into these four functional phases based on actual heel-strike and toe-off events, and each phase was subsequently time-normalized to 100 data points.

While informative, this dimensionality reduction discards critical temporal dynamics and may obscure transient neuromuscular adaptations, particularly during phase transitions where balance control is most challenged [30] . In contrast, Statistical Parametric Mapping (SPM) enables hypothesis testing across the entire normalized gait cycle without *a priori* temporal discretization, avoiding regional focus bias and Type I error inflation while pinpointing the exact instants where coordination strategies diverge across age groups, fall history, and speed demands [31] .

Therefore, this study aimed to evaluate sagittal-plane lower-limb joint-coupling coordination and its continuous variability across walking speeds (80%, 100%, and 120% PWS) in physically active young adults, older non-fallers, and older fallers by integrating modified vector coding with statistical parametric mapping (SPM). We hypothesized that (1) young adults (the control group) would exhibit greater coordinative variability than both older-adult groups; (2) older adults classified as fallers would exhibit different coordinative variability from non-fallers; and (3) coordinative variability would decrease as walking speed increased.

## 2 Methods

### 2.1 Participants

A total of 60 individuals participated in this study: 30 young adults, 17 elderly non-fallers, and 13 elderly fallers. All participants reported engaging in more than one hour of physical exercise at least three times a week. Elderly participants were classified as fallers if they reported three or more falls in the preceding 24 months, and as non-fallers if they reported no falls. They voluntarily signed an informed consent form. Next, they were submitted to protocols previously approved by the Local Research Ethics Committee (protocol 1.003.935). A summary of participant characteristics is presented in Table 1.

**TABLE 1.** Group means for age, height, body mass, and preferred walking speed (PWS)

| Group mean | Y (n=30; 17♂, 13♀) | ENF (n=17; 10♂, 7♀) | EF (n=13; 5♂, 8♀) |
|---|---|---|---|
| Age (years) | 25.90(6.05) | 66.68(5.74) | 65.22(4.44) * |
| Height (m) | 1.70 (0.13) | 1.65 (0.09) | 1.67 (0.08) |
| Mass (kg) | 68.88 (15.90) | 68.37 (12.81) | 66.31 (9.75) |
| PWS (km/h) | 4.74 (0.53) | 3.89 (0.48) | 3.71 (0.52) * |

There were no significant differences for body mass and height. However, age and PWS were significantly different between young and older adults.

### 2.2 Equipment

Kinematic data were collected using a 3D motion capture system (Vicon, Oxford Metrics, Oxford, UK) containing 12 infrared cameras operating at 100 Hz. Sixteen reflective markers, selected according to the Vicon Plug-in-Gait lower-body model, were attached at the following locations: right and left anterior-superior iliac spine, right and left thigh, right and left knee, right and left leg, right and left ankle, right and left 2*^nd^* metatarsal head, and right and left heel for movement registration.

### 2.3 Data Analysis

Following a 4-minute treadmill familiarization period, each participant’s PWS was determined according to established procedures.[32] Participants then completed three randomized 1-minute walking trials at 80%, 100%, and 120% PWS, interspersed with 1-minute rest intervals [33]. Raw marker trajectories were low-pass filtered using a zero-lag, fourth-order Butterworth filter (8 Hz cutoff). Twenty consecutive gait cycles per condition were identified from heel-strike events, and each cycle was time-normalized.(Souza et al., 2017)(WHITTLESEY, D.; GORDON, E.; CALDWEEL, G. E. ; HAMILL, J.; KAMEN, G.; SAUNDERS, 2004) Specifically, γ was derived from the orientation of the vector linking consecutive time samples on distal-versus-proximal joint angle-angle diagrams. The coupling angle represents a unique spatial relationship for each instant from which four patterns of coordination can be identified: in-phase, anti-phase, proximal joint and distal joint dominance (Chang et al., 2008; Hafer et al., 2016). A modified vector coding technique was used to analyze gait coordination, as described elsewhere.(Needham et al., 2020)

The four coordination patterns are defined by a polar diagram divided into sectors of 45° each, as shown in Fig. 1. The phase pair (centered on the positive diagonal of 45 ° and 225 °) rotates in the same direction, the antiphase pair (centered on the negative diagonal of 135 ° and 315 °) rotates in opposite directions (Needham et al., 2020). The values shown around the diagram in Fig. 1 indicate the percentage of proximal or distal dominance. Segment/joint dominance is determined by the percentage exceeding 50%, up to complete proximal dominance at 0°/180°/360° (Distal 0% - Proximal 100%) or full distal dominancy at 90° / 270° (Distal 100% - Proximal 0%) (Needham et al., 2020). The equal dominancy of both segments/joints can be expressed as Distal 50% - Proximal 50%.

**Fig. 1.**
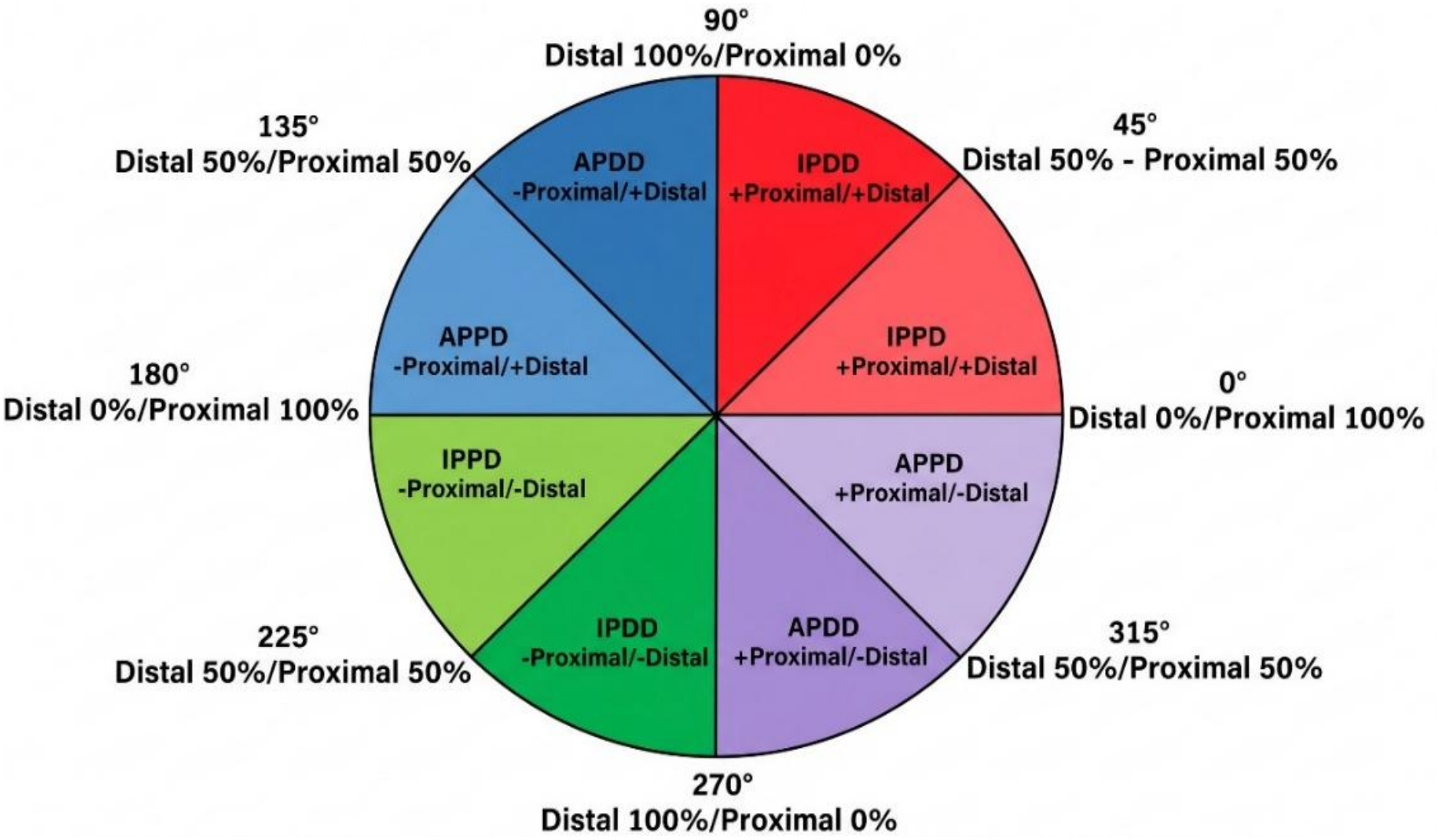
A polar plot of coupling angle showing the coordination pattern classification scheme (adapted from Needham et al. [19]). IPPD = In-phase with proximal dominancy, IPDD = In-phase with distal dominancy, APDD = Anti-phase with distal dominancy and APPD = Anti-phase with proximal dominancy.

This classification divides the unit circle into 400 gradians, with each quadrant represented by 100 gradians. When gradians are converted to percentages, equal contribution from both segments is expressed as D50-P50. The dominance of a segment is recognized by a percentage above 50 until full proximal dominance is reached at right angles of 0°; 360 ° / 180 ° (D0 - P100) or complete distal dominance at 90° or 270° (D100 - P0). According to Figure 1, four colors were chosen (red, blue, green and purple), one for each of the four quadrants of the unit circle. The transition between two scale tones of the same color represents a change in dominancy from proximal to distal segment, or vice versa. Because the vector coding technique captures only the spatial orientation between two joints over time, the inter-data point range of motion (IDP-ROM) was also incorporated to quantify joint excursion amplitude, which is represented by the black line superimposed on the coupling angle.

### 2.4 Statistical Analysis

Continuous coupling angle variability (CAV) trajectories across each normalized gait cycle phase (1-100% of FDS, SS, SDS, and SW) were analyzed using one-dimensional Statistical Parametric Mapping (SPM1D). For each joint pair (hip-knee, knee-ankle, and hip-ankle) and gait phase, a two-way mixed-design ANOVA (spm1d.stats.anova2onerm) was performed with Group (Y, ENF, and EF) as the between-subjects factor and Walking Speed (80%, 100%, and 120% PWS) as the within-subjects factor. When significant main effects or Group × Speed interactions were detected (α = 0.05), post-hoc two-tailed two-sample or paired SPM {t}-tests with Bonferroni correction (αBonf = 0.05 / 3 = 0.0167) were conducted to identify specific supra-threshold clusters. In addition, to maintain direct comparability with previous discrete vector coding studies, phase-averaged coupling angles (γ) and CAV values were compared across groups and speeds using one-way ANOVAs with Bonferroni post-hoc tests. All statistical analyses were implemented in MATLAB (R2026a, MathWorks, Natick, MA, USA) using the open-source spm1d package (v.M0.1, www.spm1d.org).

## 3 Results

No significant between-group differences were observed in height or body mass, whereas age and PWS differed significantly between young and older adults (Table 1). Fig. 2 shows the angular displacement of the studied joints at each speed.

**Figure 2.**
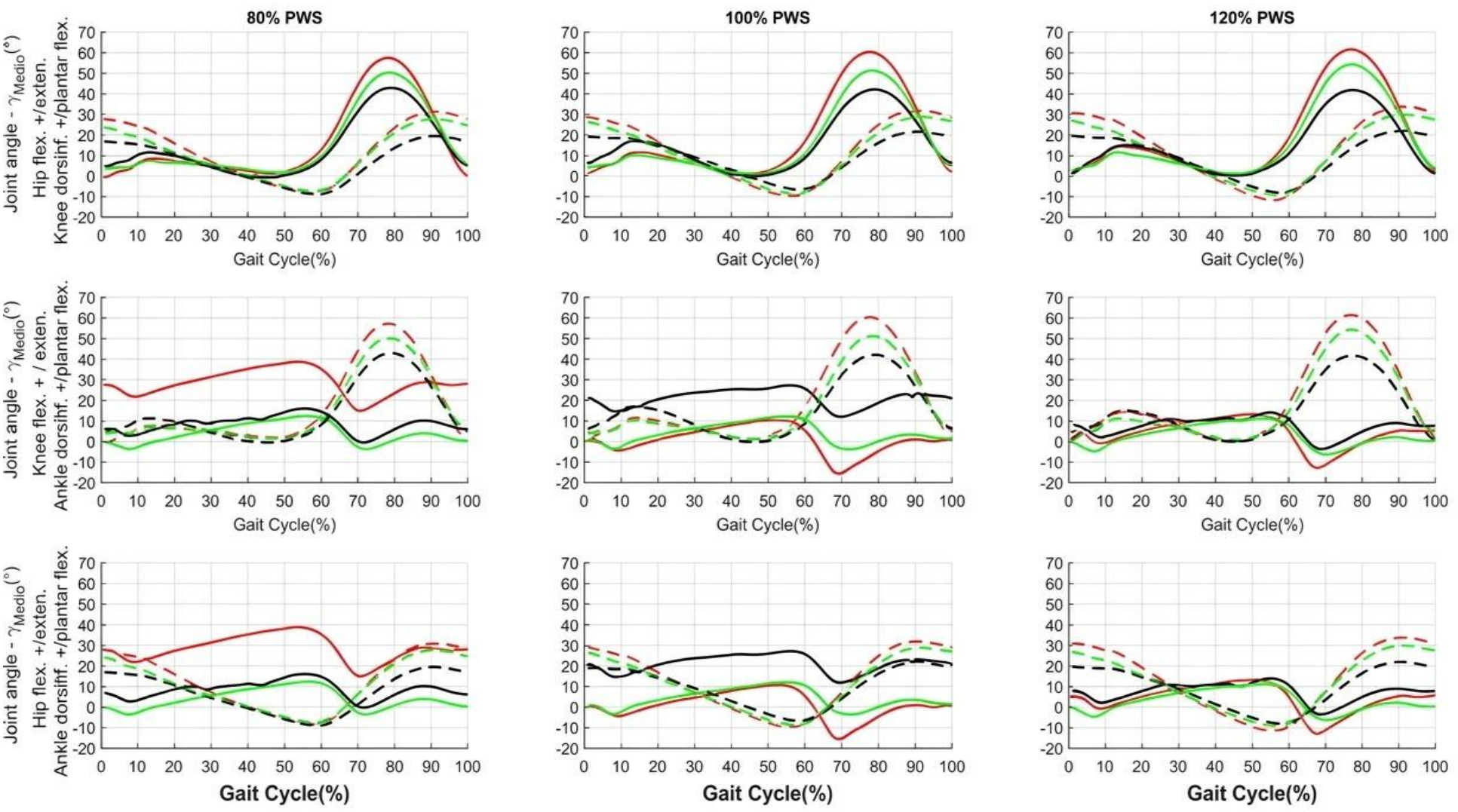
Angular displacement diagram. Dashed lines: proximal joint, Solid lines: distal joint. Red = Young, Black = Elderly Non-Fallers, Green = Elderly Fallers.

For visualization, coupling angle and variability maps were generated as proposed by Needham et al. [19]. The coordination pattern, the mean coupling angle (MCA), and mean variability coordination (MCAV) of the three joint pairs in the sagittal plane for seven randomly selected participants (P1-P7) from each group are shown. At each instant in time, the coupling angle is assigned a color based on the polar position within a coordination pattern classification. Data bars were used to plot the segmental dominancy profile in a movement cycle. Figure 3 shows the hip-knee coupling angle, mean coupling angle (MCA), and mean coupling angle variability (MCAV). Seven participants were randomly selected from each group to maintain figure readability.

**Fig. 3.**
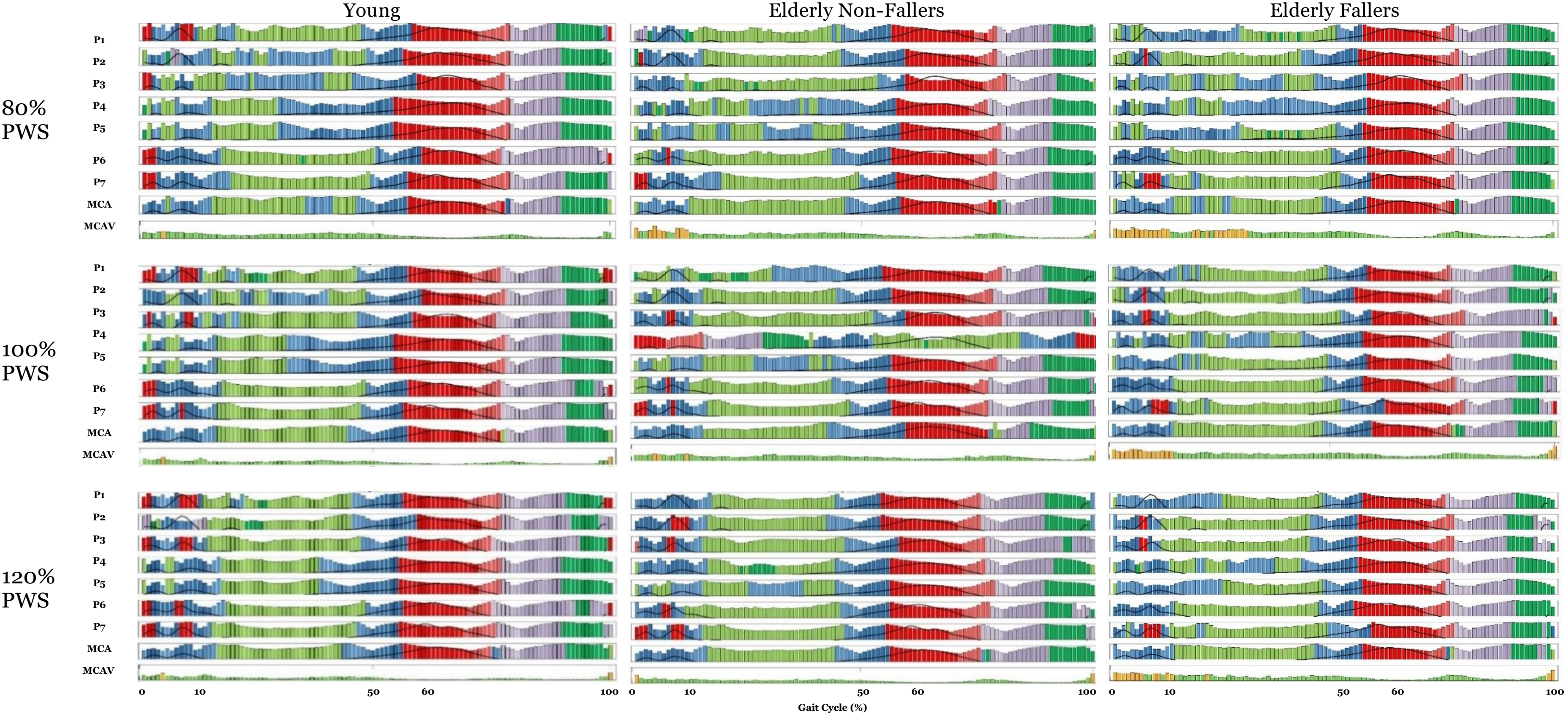
Mapping of coupling angle, segmental dominance and IDP-ROM profile illustrating Hip-Knee coordination in the sagittal plane for 7 participants (P1-P7) in the groups Young, Elderly Non-Fallers and Fallers, respectively, for 80% PWS, 100% PWS and 120% PWS. Finally, the mean coupling angle (MCA) and mean coupling angle variability (MCAV) are presented. As a viewing mode, the scale for IDP-ROM (right vertical axis) in the figures is 0-5°.

Figure 4 shows the knee-ankle coupling angle, mean coupling angle (MCA), and mean coupling angle variability (MCAV).

**Fig. 4.**
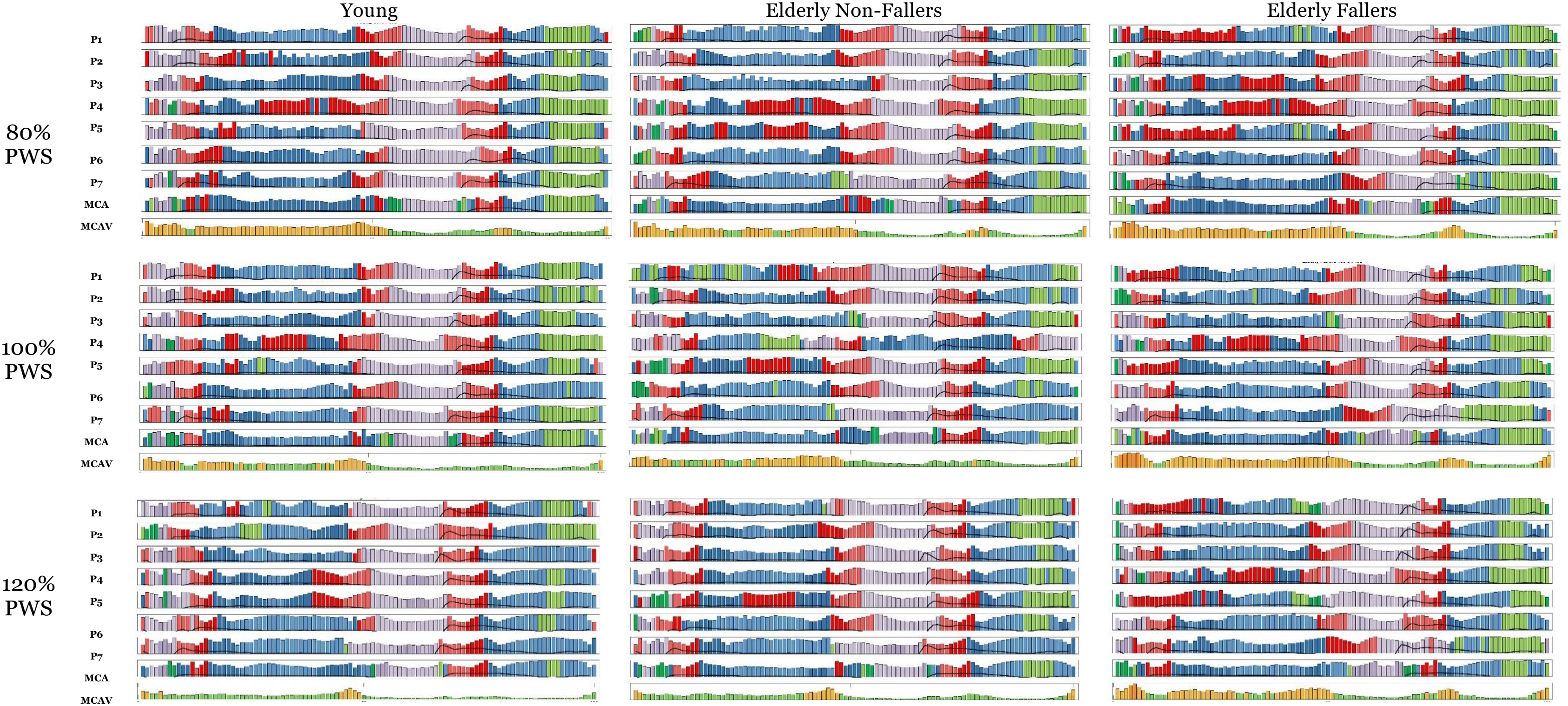
Mapping of coupling angle, segmental dominance and IDP-ROM profile illustrating Knee-Ankle coordination in the sagittal plane for 7 participants (P1-P7) in the groups Young, Elderly Non-Fallers and Fallers, respectively, for 80% PWS, 100% PWS and 120% PWS. Conventions and thresholds are identical to Fig. 3.

Figure 5 shows the hip-ankle coupling angle, mean coupling angle (MCA), and mean coupling angle variability (MCAV).

**Fig. 5.**
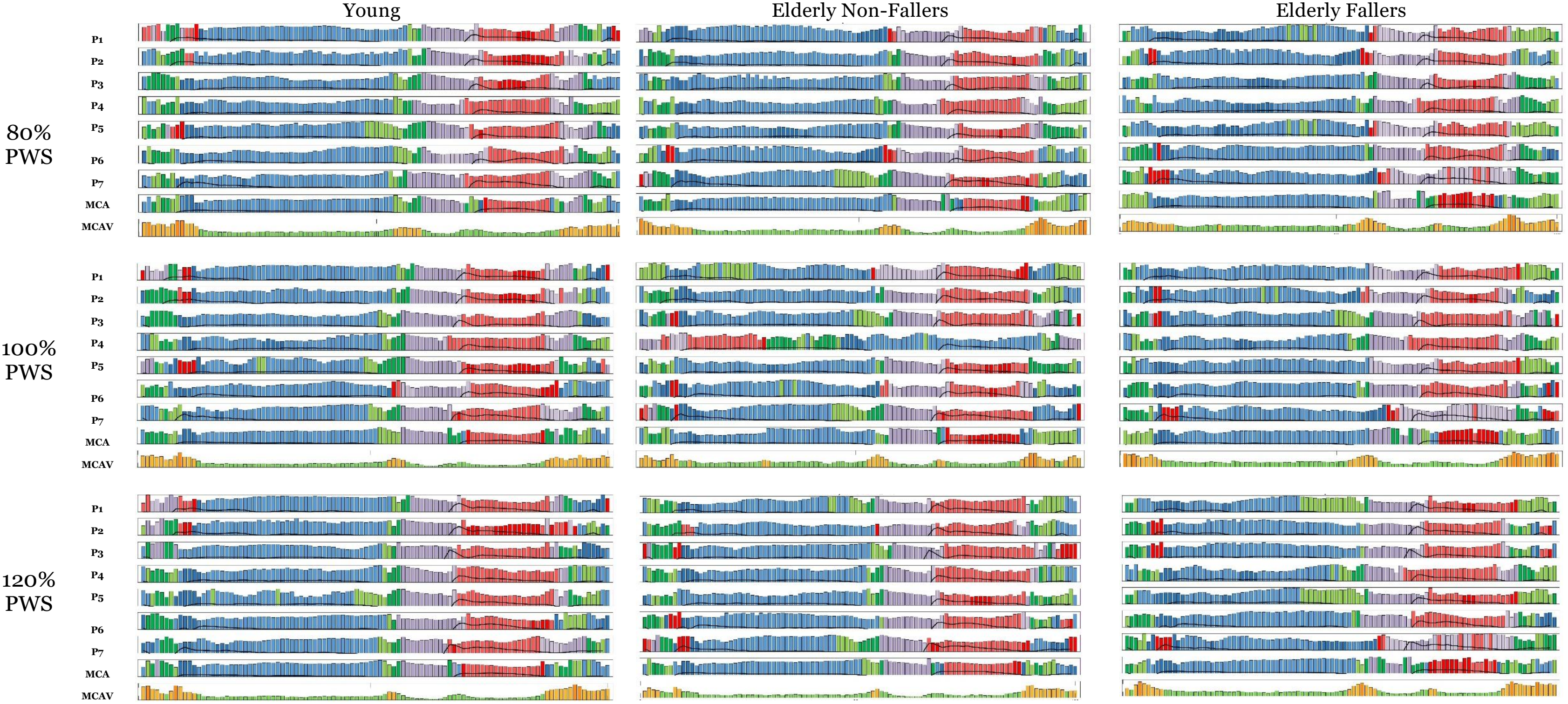
Mapping of coupling angle, segmental dominance and IDP-ROM profile illustrating Hip-Ankle coordination in the sagittal plane for 7 participants (P1-P7) in the groups Young, Elderly Non-Fallers and Fallers, respectively, for 80% PWS, 100% PWS and 120% PWS. Conventions and thresholds are identical to Fig. 3.

Figure 6 presents the frequency of each coordination pattern across the three groups. Unlike the preceding figures, it shows the entire gait cycle rather than phase-specific dominance.

**Fig. 6.**
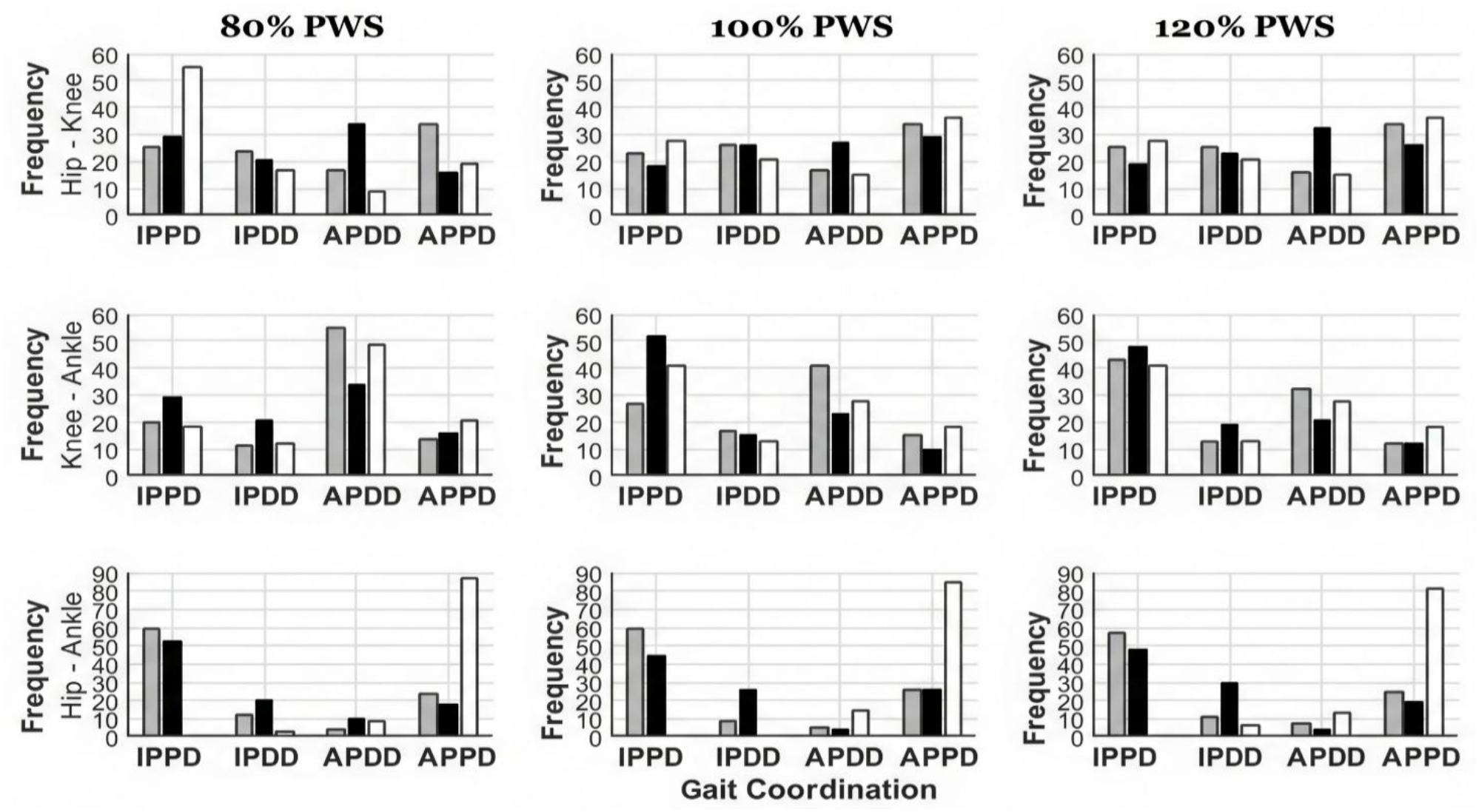
Coordination standards for joint pairs to be met for each group and each speed. Young (gray), Elderly non-Fallers (black) and Elderly Fallers (white). IPPD: In-Phase with proximal dominancy, IPDD: In-Phase with distal dominancy, APDD: Anti-phase with distal dominancy and APPD: Anti-phase with proximal dominancy.

Figures 7, 8, and 9 illustrate the continuous SPM1D two-way mixed ANOVA {F} trajectories (main effects of Group and Walking Speed, and Group × Speed interaction) for CAV across the four gait cycle phases in the knee-ankle, hip-knee, and hip-ankle couplings, respectively.

**Fig. 7.**
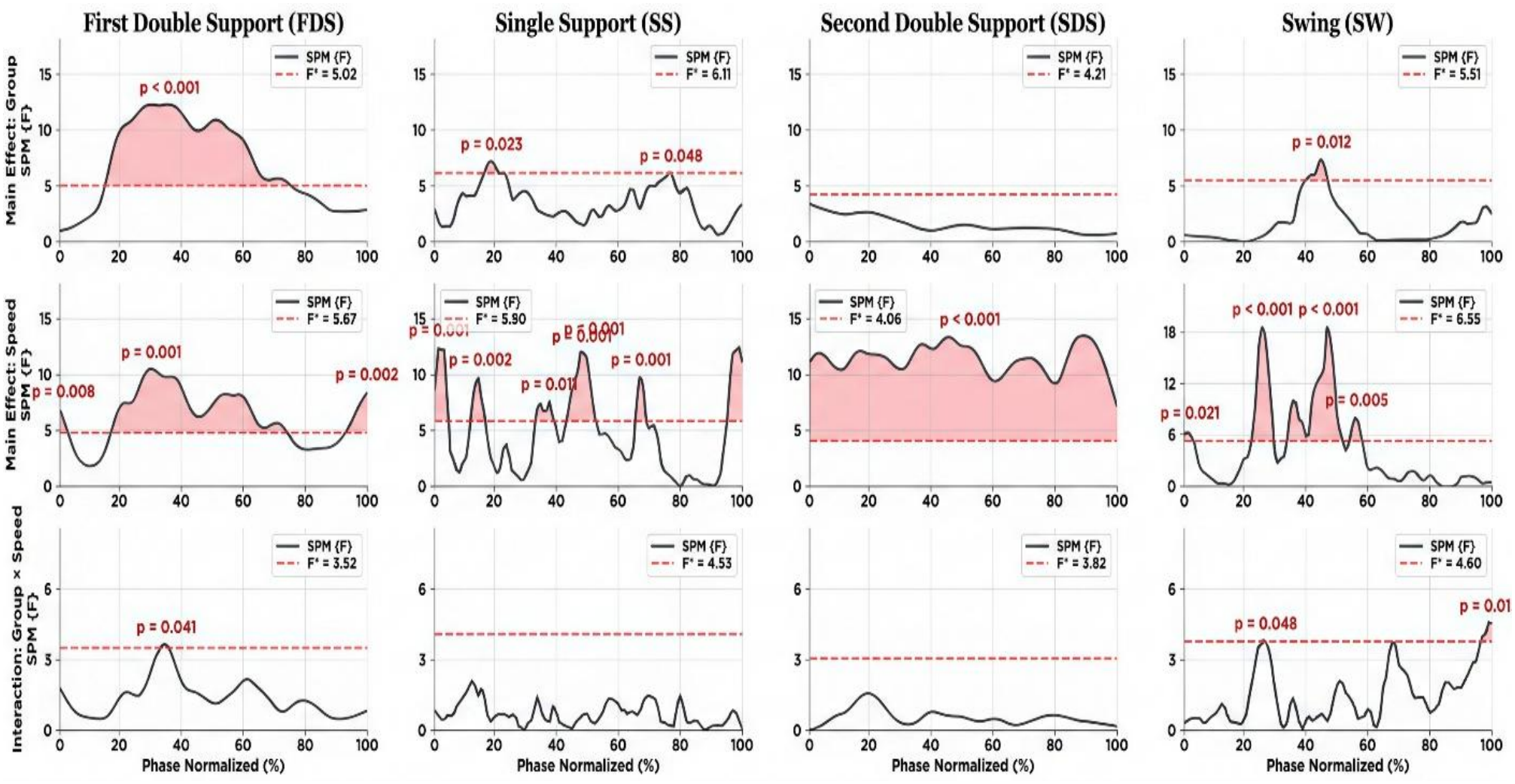
SPM1D two-way mixed ANOVA {F} trajectories for knee-ankle coupling angle variability (CAV) across normalized gait cycle phases (FDS, SS, SDS, and SW). Top row: Group main effect (df = 2, 59); middle row: Walking Speed main effect (df = 2, 118); bottom row: Group × Speed interaction (df = 4, 118). Horizontal red dashed lines indicate the critical random field theory threshold (F*, α = 0.05), and shaded red areas denote statistically significant supra-threshold clusters.

**Fig. 8.**
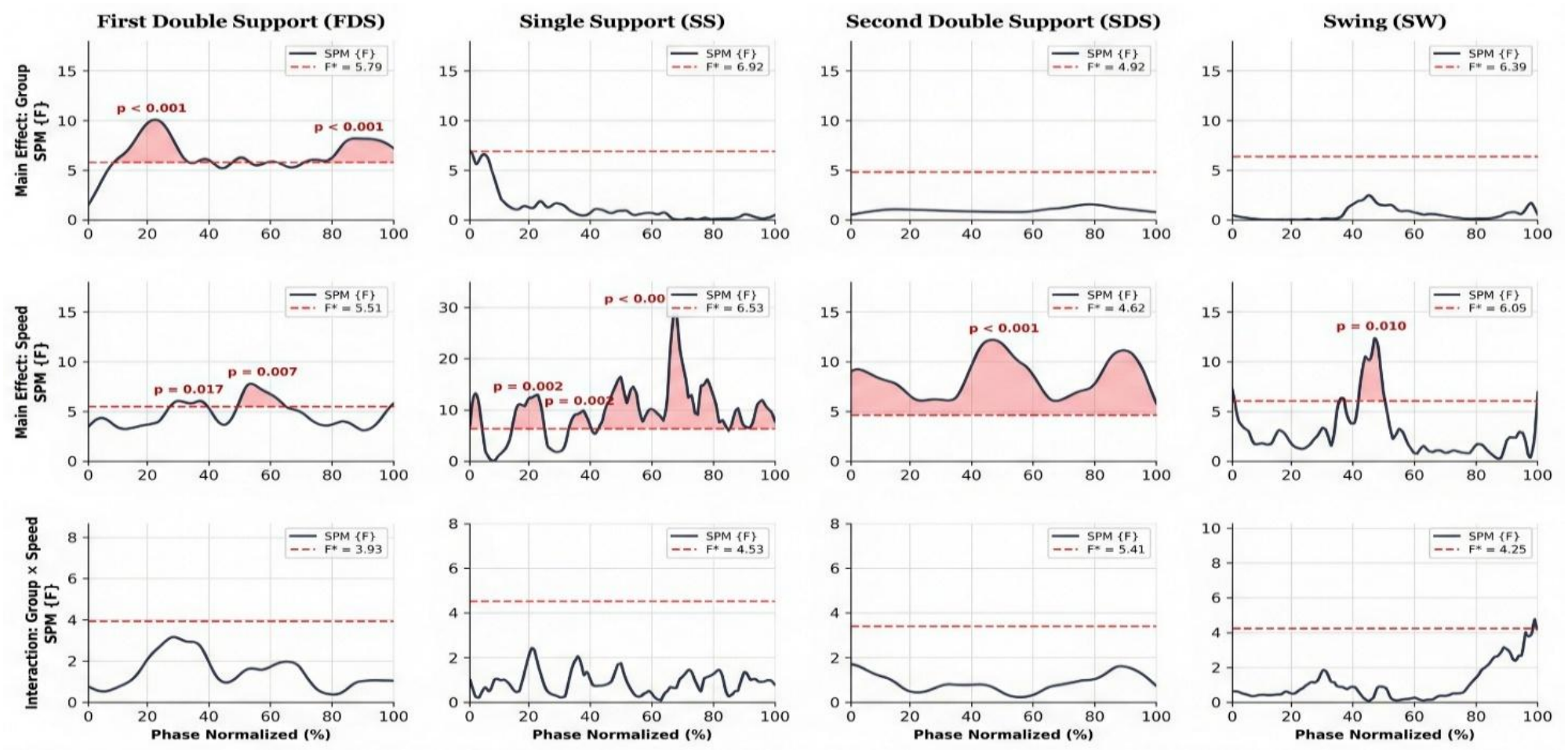
SPM1D two-way mixed ANOVA {F} trajectories for hip-knee coupling angle variability (CAV) across normalized gait cycle phases (FDS, SS, SDS, and SW). Conventions and thresholds are identical to Fig. 7.

Across all three lower-limb couplings (Figs. 7-9), coordinative variability (CAV) was strongly modulated by both Group and Walking Speed (*p* < 0.05). Group main effects were most prominent during double-support phases, specifically throughout FDS for the knee-ankle (16-75%, *p* < 0.001) and hip-knee (7-51% and 70-100%, *p* ≤ 0.002) couplings, and during mid-FDS (49-60%, *p* = 0.011) and late SDS (59-93%, *p* < 0.001) for the hip-ankle coupling, with minor clusters also observed in SS and mid-SW for knee-ankle and initial SS for hip-knee. Post-hoc SPM {*t*}-tests (*α* = 0.0167) demonstrated that faller older adults (EF) consistently exhibited significantly higher CAV than young adults (Y) across these double-support intervals (*p* ≤ 0.005), whereas non-faller older adults (ENF) differed from Y only during late SS in knee-ankle (*p* = 0.015) and terminal FDS at 120% PWS in hip-knee (*p* = 0.008). Walking Speed exerted a pervasive main effect across all gait phases in every coupling (*p* ≤ 0.021), characterized by a progressive reduction in CAV as speed increased from 80% to 120% PWS (*p* < 0.0167). Finally, significant Group × Speed interactions emerged primarily during FDS and terminal SW (*p* ≤ 0.041), where simple-effect analyses revealed that EF exhibited significantly greater CAV than ENF during mid-FDS at 100% and 120% PWS for knee-ankle (*p* ≤ 0.010) and at 120% PWS for hip-ankle (*p* = 0.011).

**Fig. 9.**
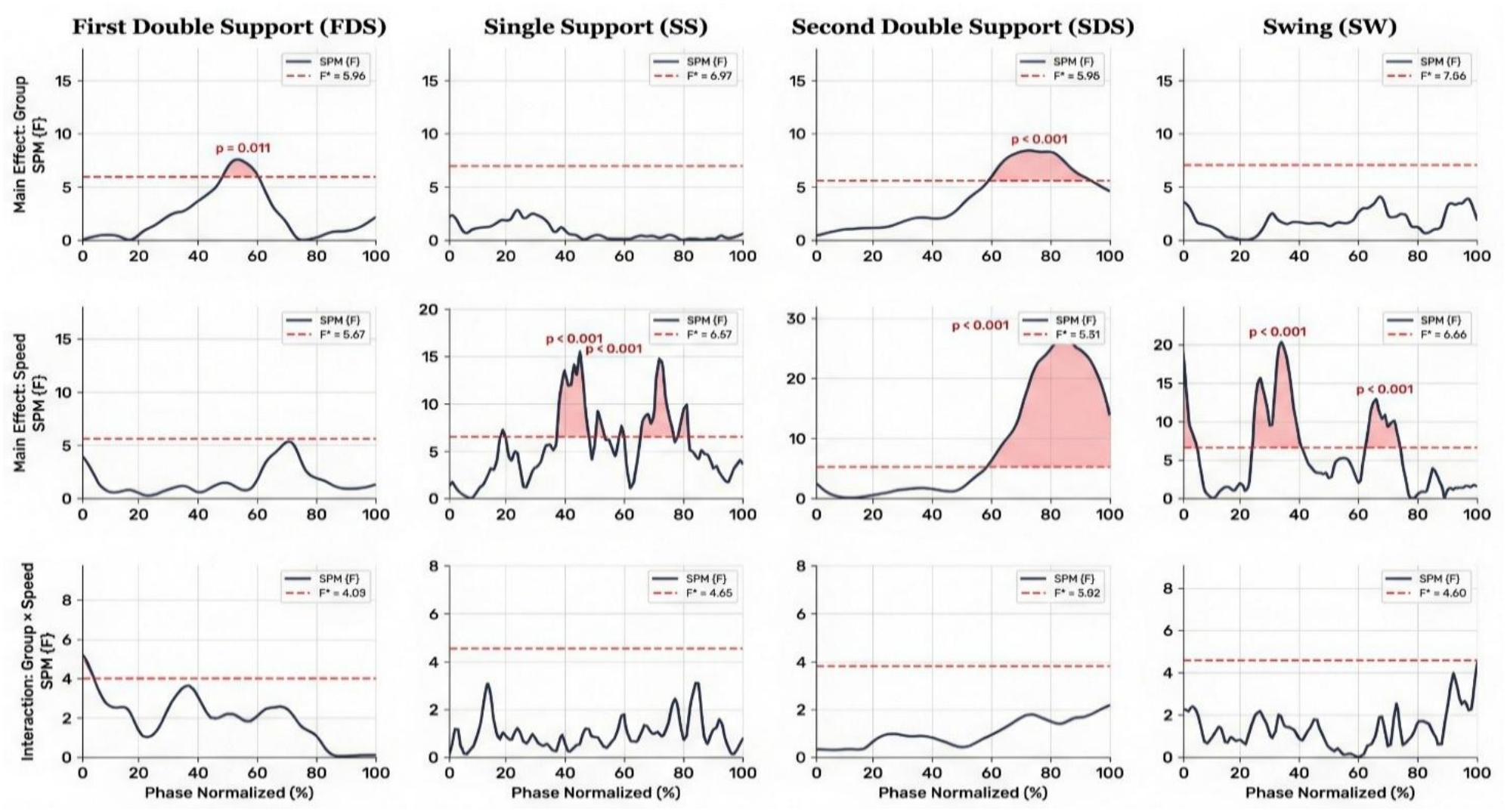
SPM1D two-way mixed ANOVA {F} trajectories for hip-ankle coupling angle variability (CAV) across normalized gait cycle phases (FDS, SS, SDS, and SW). Conventions and thresholds are identical to Fig. 7.

## 4 Discussion

The aim of the present study was to quantify sagittal plane lower-limb inter-joint coordination and coordinative variability (CAV) in physically active older non-fallers and fallers using a modified vector coding technique across walking speeds at 80%, 100%, and 120% of preferred walking speed±20% (80%, 100%, and 120% PWS). Kinematics were collected during treadmill walking, and the hip-knee, knee-ankle, and hip-ankle couplings were analyzed across four functional gait phases: first double support (FDS), single support (SS), second double support (SDS), and swing (SW) by integrating continuous one-dimensional statistical parametric mapping (SPM) with discrete phase comparisons against a physically active young adult control group.

The results demonstrated that coordination and CAV were sensitive to walking speed across all three groups. Specifically, older non-fallers (ENF) exhibited the highest discrete CAV values across most gait phases at 80% PWS, whereas at 100% PWS both older adult groups displayed comparable or alternating elevations, and at 120% PWS older fallers (EF) consistently exhibited the highest mean CAV values, followed by ENF and young adults (Table 3 and Fig. 6). These findings refute our first hypothesis, which predicted greater coordinative variability in young adults across all speeds. Sadeghi et al. [24], analyzing the same lower-limb couplings in older fallers and non-fallers at preferred walking speed, similarly reported higher overall CAV in non-fallers alongside localized elevations in fallers, although their cohort was not restricted to physically active older adults and did not include a young reference group. From a motor-control perspective, whereas sedentary aging is often associated with movement rigidity and reduced degrees of freedom that concentrate repetitive mechanical stress on tissues [27], physically active older adults may preserve a broader motor repertoire. In this active population, higher CAV compared with young adults likely reflects ongoing sensorimotor exploration and active compensatory adjustments required to maintain dynamic equilibrium on a moving treadmill belt.

**Table 2.** summarizes significant differences in coupling angle (γ) for the analyzed joint pairs across gait-cycle phases (first double support, single support, second double support, and swing) and walking speeds.

|  |  | **Y** |  |  | **ENF** |  |  | **EF** |  |  | **Differences** |  |  |  |  |  |
| **Joint Pair** | **Gait Cycle Phase** | **Gamma** |  |  | **Gamma** |  |  | **Gamma** |  |  | **p\*** |  |  | **p+** |  |  |
|  |  | 80% | 100% | 120% | 80% | 100% | 120% | 80% | 100% | 120% | 80% | 100% | 120% | Y | ENF | EF |
|---|---|---|---|---|---|---|---|---|---|---|---|---|---|---|---|---|
| **Hip vs Knee** | First DS | 108.7±14.7**<sup>1,2</sup>** | 106.3±12.8**<sup>3</sup>** | 101.8±13.6**<sup>4</sup>** | 129.5±15.2**<sup>1</sup>** | 130.7±16.7**<sup>3</sup>** | 119.9±13.9**<sup>4</sup>** | 134.8±11.7**<sup>2</sup>** | 109.0±9.7 | 112.4±18.7 | **p<0.001<sup>1,2</sup>** | **0.009<sup>3</sup>** | **0.002<sup>4</sup>** | NS | NS | NS |
|  | Single Support | 185.9±34.4**<sup>5,a</sup>** | 189.7±40.1 | 190.3±43.2**<sup>a</sup>** | 184.9±23.7 | 185.7±34.1 | 187.2±37.7 | 184.4±23.0**<sup>5</sup>** | 186.9±10.0 | 183.3±32.1 | **0.040<sup>5</sup>** | NS | NS | **0.021<sup>a</sup>** | NS | NS |
|  | Second DS | 128.7±11.4**<sup>b</sup>** | 116.1±7.8**<sup>6</sup>** | 112.2±4.5**<sup>b</sup>** | 134.8±14.9 | 117.7±8.6**<sup>6</sup>** | 116.3±6.7 | 120.9±13.4 | 131.2±10.0 | 127.1±8.0 | NS | **0.042<sup>6</sup>** | **0.041<sup>7</sup>** | **0.028<sup>b</sup>** | NS | NS |
|  | Swing | 173.4±76.9 | 177.4±78.1 | 181.8±77.7 | 179.7±76.8 | 177.4±76.2 | 179.7±78.7 | 171.4±84.1 | 177.7±77.3 | 180.9±75.6 | NS | NS | NS | **0.034<sup>c</sup>** | NS | NS |
| **Knee vs Ankle** | First DS | 244.1±77.3**<sup>8</sup>** | 229.9±81.3**<sup>9</sup>** | 227.4±106.2**<sup>10</sup>** | 215.5±79.3 | 216.5±79.2 | 209.9±79.5**<sup>10</sup>** | 200.4±56.6**<sup>8</sup>** | 200.7±74.4**<sup>9</sup>** | 195.7±73.4 | **p<0.001<sup>8</sup>** | **0.004<sup>9</sup>** | **p<0.001<sup>10</sup>** | NS | NS | NS |
|  | Single Support | 126.2±25.6 | 129.8±28.5 | 132.0±33.9 | 121.6±21.0 | 120.1±22.0 | 130.2±27.9 | 129.7±18.7 | 145.1±27.5 | 149.2±36.6 | NS | NS | NS | NS | NS | NS |
|  | Second DS | 198.7±74.2**<sup>d</sup>** | 213.9±66.1 | 236.7±51.8**<sup>d</sup>** | 157.9±91.1**<sup>e</sup>** | 201.1±92.3 | 234.8±64.5**<sup>e</sup>** | 178.9±54.1 | 181.8±57.8 | 222.0±73.4 | NS | NS | NS | NS | **0.037<sup>d,e</sup>** | NS |
|  | Swing | 175.9±69.9**<sup>11,g</sup>** | 173.2±68.4**<sup>f</sup>** | 165.0±60.0**<sup>f,g</sup>** | 184.0±72.5 | 173.4±73.2 | 167.1±71.7**<sup>12</sup>** | 198.8±66.4<sup>11</sup> | 181.3±62.3 | 177.7±58.0**<sup>12</sup>** | **0.015<sup>11</sup>** | NS | **0.045<sup>12</sup>** | **p<0.001<sup>f</sup>** | **p<0.001<sup>g</sup>** | NS |
| **Hip vs Ankle** | First DS | 213.9±53.6 | 212.9±58.1 | 207.1±72.7**<sup>13</sup>** | 199.9±47.5 | 200.7±46.6 | 203.0±51.1**<sup>13,14</sup>** | 191.2±34.9 | 205.1±48.4 | 201.5±45.0**<sup>14</sup>** | NS | NS | **0.004<sup>13,14</sup>** | NS | NS | NS |
|  | Single Support | 147.7±21.0 | 148.7±27.6 | 147.9±28.5 | 150.4±16.4 | 147.9±22.0 | 147.1±24.6 | 150.7±14.6 | 162.6±21.1 | 164.2±27.0 | NS | NS | NS | NS | NS | NS |
|  | Second DS | 199.8±34.5 | 209.0±37.4 | 217.8±35.7 | 181.4±41.6 | 208.4±38.3 | 219.1±48.1 | 191.5±28.7 | 187.2±40.9 | 205.9±40.9 | NS | NS | NS | NS | **0.028<sup>h</sup>** | NS |
|  | Swing | 160.9±80.4**<sup>i</sup>** | 151.3±77.6 | 139.3±71.0**<sup>i</sup>** | 169.2±87.5**<sup>15,j</sup>** | 155.8±83.6 | 145.6±84.6**<sup>j</sup>** | 178.1±73.4**<sup>15</sup>** | 159.5±75.8 | 151.4±74.7 | **0.032<sup>15</sup>** | NS | NS | **p<0.001<sup>i</sup>** | **0.002<sup>j</sup>** | NS |

Values expressed as mean ± standard deviation. DS = Double Support. NS = Not Significant. *p\** Significant differences between groups (one-way ANOVA), Bonferroni test *post hoc*: 1 = 0.014, 2 = 0.003, 3 < 0.001, 4 < 0.001, 5 = 0.017, 6 = 0.009, 7 = 0.014, 8 < 0.001, 9 < 0.001, 10 < 0.001, 11 =0.021, 12 = 0.009, 13 < 0.001, 14 = 0.006. *p*<sup>+</sup> Significant differences between speeds (one-way ANOVA), Bonferroni test post hoc: a= 0.008, b=0.007, c=0.009, d=0.007, e=0.003, f=0.016, g=0.012, h<0.001, i <0.001, j<0.001. Pairs of lowercase numbers (between groups) indicate significant pairwise comparisons.

**Table 3.** summarizes significant differences in coupling angle variability (CAV) for the analyzed joint pairs across gait-cycle phases (first double support, single support, second double support, and swing) and walking speeds.

|  |  | **Y** |  |  | **ENF** |  |  | **EF** |  |  | **Differences** |  |  |  |  |  |
| **Joint Pair** | **Gait Cycle Phase** | **CAV** |  |  | **CAV** |  |  | **CAV** |  |  | **p\*** |  |  | **p+** |  |  |
|  |  | 80% | 100% | 120% | 80% | 100% | 120% | 80% | 100% | 120% | 80% | 100% | 120% | Y | ENF | EF |
|---|---|---|---|---|---|---|---|---|---|---|---|---|---|---|---|---|
| **Hip vs Knee** | First DS | 17.2±3.4<sup>a</sup> | 15.2±3.0<sup>1,2,a</sup> | 13.2±3.7<sup>3</sup> | 23.4±3.0 | 16.3±1.7<sup>1</sup> | 14.2±2.8 | 21.0±3.2 | 18.9±3.3<sup>2</sup> | 17.8±3.7<sup>3</sup> | NS | **0.012<sup>1,2</sup>** | **p<0.001<sup>3</sup>** | **0.014<sup>a</sup>** | NS | NS |
|  | Single Support | 17.5±1.8<sup>b</sup> | 14.6±1.5<sup>b</sup> | 13.4±1.7<sup>4</sup> | 21.4±3.0 | 17.3±2.6 | 15.1±1.6<sup>4</sup> | 20.1±2.2 | 16.1±2.3 | 15.7±2.0 | NS | NS | **0.036<sup>4</sup>** | **p<0.001<sup>b</sup>** | NS | NS |
|  | Second DS | 13.9±2.2 | 12.0±2.0 | 10.3±2.6 | 16.3±1.6 | 11.7±1.7 | 10.5±2.8 | 15.6±3.5 | 15.2±2.3 | 13.2±2.1 | NS | NS | NS | NS | NS | NS |
|  | Swing | 11.1±3.0 | 10.0±3.0 | 9.2±3.1 | 12.7±3.8 | 9.6±3.4 | 8.5±3.8 | 11.8±4.5 | 13.0±4.7 | 11.8±4.1 | NS | NS | NS | NS | NS | NS |
| **Knee vs Ankle** | First DS | 22.2±4.3<sup>5</sup> | 20.0±3.4<sup>6</sup> | 17.7±4.2<sup>8</sup> | 27.7±3.5 | 22.3±3.1<sup>7</sup> | 19.6±3.4<sup>9</sup> | 23.3±4.6<sup>5</sup> | 23.1±5.5<sup>6,7</sup> | 27.5±4.8<sup>8,9</sup> | **0.013<sup>5</sup>** | **p<0.001<sup>6,7</sup>** | **p<0.001<sup>8,9</sup>** | NS | NS | NS |
|  | Single Support | 23.5±3.0 | 21.1±3.0 | 19.9±4.0<sup>10</sup> | 27.9±3.8 | 25.9±5.3 | 23.3±4.6 | 27.1±3.8 | 24.2±4.4 | 24.2±4.9<sup>10</sup> | NS | NS | **0.039<sup>10</sup>** | NS | NS | NS |
|  | Second DS | 16.1±4.4 | 14.6±3.2 | 11.5±3.0 | 18.6±3.0 | 15.8±2.9 | 11.6±2.9 | 18.7±4.2 | 15.8±2.5 | 18.7±3.4 | NS | NS | NS | NS | NS | NS |
|  | Swing | 14.4±3.9<sup>11</sup> | 13.7±3.2 | 12.4±2.6 | 17.0±5.0 | 13.5±4.3 | 11.7±4.0 | 17.6±5.8<sup>11</sup> | 16.8±4.5 | 17.9±4.9 | **0.002<sup>11</sup>** | NS | NS | NS | NS | NS |
| **Hip vs Ankle** | First DS | 28.8±7.1 | 26.5±6.5 | 26.0±8.3<sup>13</sup> | 29.8±4.2 | 24.4±5.2<sup>12</sup> | 23.1±5.8<sup>14</sup> | 28.0±5.9 | 25.3±4.2<sup>12</sup> | 26.2±5.9<sup>13,14</sup> | NS | **0.007<sup>12</sup>** | **p<0.001<sup>13,14</sup>** | NS | NS | NS |
|  | Single Support | 17.7±3.6 | 17.1±3.7 | 15.4±3.6 | 20.9±3.6 | 18.3±3.3 | 16.4±2.9 | 20.4±3.0 | 17.6±3.2 | 17.1±3.1 | NS | NS | NS | NS | NS | NS |
|  | Second DS | 19.9±3.5<sup>15,c</sup> | 19.6±5.5<sup>16</sup> | 15.9±4.1<sup>c</sup> | 22.1±6.3<sup>15,d</sup> | 20.3±6.9<sup>16</sup> | 18.2±5.9<sup>d</sup> | 24.3±4.7 | 23.4±2.5 | 21.8±4.2 | **0.002<sup>15</sup>** | **0.027<sup>16</sup>** | NS | **0.032<sup>c</sup>** | **p<0.001<sup>d</sup>** | NS |
|  | Swing | 18.3±7.3 | 17.1±7.7 | 16.4±7.7 | 22.0±8.4<sup>e</sup> | 17.5±7.1 | 15.5±6.8<sup>e</sup> | 23.3±9.0 | 21.0±9.4 | 22.8±10.5 | NS | NS | NS | NS | **0.043<sup>e</sup>** | NS |

Values expressed as mean ± standard deviation. DS = Double Support. NS = Not Significant. *p\** Significant differences between groups (one-way ANOVA), Bonferroni test *post hoc*: 1=0.013, 2=0.003, 3=0.002, 4=0.0045, 5<0.001, 6<0.001, 7=0.012, 8<0.001, 9<0.001, 10<0.001, 11=0.013, 12=0.002, 13<0.001, 14<0.013, 15=0.0046, 16=0.002. *p*<sup>+</sup> Significant differences between speeds (one-way ANOVA), Bonferroni test post hoc: a= 0.009, b=0.008, c=0.009, d=0.001, e=0.002. Pairs of lowercase numbers (between groups) indicate significant pairwise comparisons.

Furthermore, clear differences in coordinative variability emerged between the older adult subgroups, and increasing walking speed systematically reduced CAV across all groups and joint couplings (Table 3), confirming our second and third hypotheses. This speed-dependent reduction agrees with Bailey et al. [34], who observed decreased lower-limb CAV at higher locomotion velocities, as well as with previous gait investigations in young and older adults [8]. Walking slower than PWS (80% PWS) disrupts the passive pendulum-like mechanics of gait, prolongs stance duration, and imposes greater continuous balance and neuromuscular control demands than preferred or faster walking [30], accounting for the elevated variability observed at 80% PWS. Conversely, walking at 120% PWS on a motorized treadmill imposes stricter temporal and spatial constraints, narrowing available movement trajectories into more stereotyped patterns. While young adults and ENF successfully stabilized their inter-joint coordination under this higher-speed demand, EF exhibited a relative inability to constrain distal variability, resulting in elevated CAV at 120% PWS.

Regarding the statistically significant differences in inter-joint coordination patterns (*γ*) between older adult subgroups quantified in Table 2, fallers exhibited a predominantly anti-phase coordination pattern in hip flexion-ankle dorsiflexion with proximal hip dominance (135^∘^-180^∘^, APPD) compared with non-fallers during FDS at 120% PWS. This finding aligns with Kowalski et al. [28], who reported greater age-related variability (*p* < 0.05) in sagittal-plane hip kinematics. Excessive proximal hip dominance during weight acceptance suggests altered foot-ground clearance and landing control in fallers, increasing vulnerability to tripping or slipping at faster speeds. Concurrently, fallers displayed higher mean hip-ankle CAV during FDS than non-fallers (Table 3), indicating repeated cycle-to-cycle neuromuscular corrections during limb loading. This pattern is visually corroborated in Fig. 5, where the predominance of blue tones reflects coupling angles within the 135^∘^-180^∘^ sector.

In addition, fallers demonstrated a greater proportion of in-phase coordination with proximal dominance (180^∘^-225^∘^, IPPD) in the knee-ankle coupling during loading response and late swing compared with non-fallers (Table 2), reflecting coupled knee flexion and ankle plantar flexion. Older individuals with a history of falls frequently exhibit increased knee flexion and altered ankle plantar flexion angles during terminal swing and initial double support, consistent with the systematic review by Silva et al. [27]. Alongside the elevated knee-ankle CAV observed in fallers (Table 3), this coupling strategy likely reflects a protective adaptation aimed at securing rapid foot-ground contact and shortening single-limb stance duration.

During the swing phase at 80% PWS, fallers also exhibited a more pronounced in-phase hip-dominant coordination pattern (180^∘^-225^∘^, IPPD) in the hip-ankle coupling compared with non-fallers, characterized by greater hip excursion relative to ankle excursion during limb advancement (Table 2). In this condition, EF also showed numerically higher mean CAV values than ENF, although the discrete phase comparison did not reach statistical significance (Table 3). Reduced active ankle excursion during swing, followed by compensatory plantar flexion adjustments at foot contact, has been linked to diminished knee extensor strength in older adults with a history of falls. Because the knee extensors eccentrically regulate knee flexion during early stance, weakness in this muscle group prompts distal kinematic compensations at the ankle to preserve limb stability and caution during ground contact. In line with this mechanism, Tapanya et al. [36] demonstrated that reduced knee extensor strength in older adults is closely associated with altered lower-limb joint kinematics and compensatory distal adaptations aimed at maintaining balance and preventing falls during gait.

With respect to the segmental dominance profile quantified via the inter-data point range of motion (IDP-ROM) in Figs. 3, 4, and 5, larger excursion amplitudes consistently occurred during the phase transitions from FDS to SS and from SS to SDS across all groups. Mechanically, these transition windows correspond to weight acceptance and push-off, where increased angular excursion is required to redirect the center of mass and preserve forward progression and dynamic stability during single-to-double support transfers [8].

Crucially, the continuous SPM1D two-way mixed ANOVA provided essential temporal resolution beyond discrete phase averages, pinpointing the exact sub-phases where group and speed effects emerged. Specifically, between-group differences in CAV were predominantly localized within weight-acceptance and weight-transfer intervals, spanning FDS across all three couplings (7-100% of FDS) and mid-to-late SDS in the multi-articular hip-ankle coupling (59-93% of SDS). Post-hoc SPM {*t*}-tests revealed that EF exhibited significantly greater CAV than ENF during mid-FDS at 100% PWS (50-56% of FDS, *p* = 0.010) and 120% PWS (32-48% of FDS, *p* = 0.004) in the knee-ankle coupling, as well as during mid-FDS at 120% PWS in the hip-ankle coupling (34-39% of FDS, *p* = 0.011). These time-localized variability spikes coincide with rapid center-of-mass deceleration and contralateral limb loading, indicating that active older adults with a history of falls experience heightened neuromuscular instability precisely during double-limb support transitions when challenged by preferred and faster walking speeds. Conversely, the pervasive main effect of walking speed across all joint pairs, spanning 100% of SDS in the knee-ankle and hip-knee couplings and up to 59% of SS, confirms that slower walking (80% PWS) elevates continuous coordinative variability throughout stance and swing, whereas faster walking (120% PWS) constrains lower-limb degrees of freedom into more stereotyped trajectories.

Finally, certain limitations of this study should be acknowledged. First, our kinematic analysis was restricted to sagittal-plane joint couplings; future investigations should incorporate frontal- and transverse-plane coordination to capture multi-planar mediolateral stability mechanisms. Second, fall history was classified retrospectively over a 24-month period via self-report, which may be susceptible to recall bias when distinguishing non-fallers from single-event fallers. Third, comparisons across studies quantifying coordinative variability with different analytical techniques—such as modified vector coding, continuous relative phase, and wavelet coherence—must be interpreted with caution given their distinct mathematical formulations [7], [27], [37], [38]. Finally, although polar color-mapping visualization provides an intuitive overview of segmental dominance profiles, it should serve as a descriptive complement rather than a substitute for continuous inferential statistical methods such as SPM1D.

## 5 Conclusions

In conclusion, this study demonstrated that sagittal plane inter-joint coordination and coordinative variability (CAV) in physically active older adults are significantly modulated by walking speed. Across all groups and lower-limb joint couplings, increasing walking speed from 80% to 120% PWS systematically reduced CAV, constraining lower-limb trajectories into more stereotyped patterns. Contrary to our initial hypothesis, physically active older adults exhibited higher overall CAV than young adults, likely reflecting neuromuscular compensatory strategies developed to maintain dynamic stability. Crucially, while discrete phase averages masked subtle differences between older-adult subgroups, continuous one-dimensional Statistical Parametric Mapping (SPM1D) pinpointed that older fallers exhibited significantly greater CAV and altered proximal-distal coordination patterns (such as hip-dominant anti-phase control and compensatory knee-dominant ankle plantar flexion) specifically during weight-acceptance and double-support transitions (FDS and SDS), particularly at preferred and faster walking speeds (100% and 120% PWS). Combined with proximal to distal segmental dominance shifts during phase transitions, these findings highlight that double limb support under speed demands represents a critical window of neuromuscular vulnerability in older fallers, providing objective biomechanical targets for fall risk assessment and preventive rehabilitation programs.

## Acknowledgements

The authors are grateful to CNPq, Brazil for financial support, and CAPES-Brasil for GAGV scholarship. AOA and MFV are research fellows of CNPq-Brasil (304818/2018-6, 306205/2017-3).

## Notes

### Competing Interest Statement

The authors have declared no competing interest.

